# Single-cell regulatory networks reveal convergent transcriptional mechanisms in Parkinson’s and Alzheimer’s disease

**DOI:** 10.64898/2026.12.10.772530

**Authors:** Nisar Ahmed Shar, Stephanie Strohbuecker, David Murphy, Demis Kia, Jonathan Brenton, Steven F. Lee, Mina Ryten, Sonia Gandhi, Nicholas W Wood

## Abstract

Gene regulation is fundamental to maintaining cellular homeostasis and normal biological function. Gene regulatory networks (GRNs) provide a framework for understanding how transcription factors (TFs) and cis-regulatory elements (CREs) coordinate gene expression and how disruption of these regulatory interactions may contribute to neurodegenerative disease. Here, we constructed a cell-type-specific, enhancer-based GRN for human excitatory neurons using single-nucleus multiome data to define regulatory relationships between TFs, CREs, and target genes.

The excitatory-neuron GRN comprised 31,300 significant regulatory associations connecting 50 TFs, 6,737 candidate CREs, and 7,024 target genes. To investigate the relevance of these regulatory networks to neurodegeneration, we integrated the GRN with genome-wide association study (GWAS) data and disease-associated differential gene expression datasets from Parkinson’s disease (PD) and Alzheimer’s disease (AD).

Within the PD network, we identified regulatory connections for 68 differentially expressed genes, including 38 upregulated and 30 downregulated genes. Integration of regulatory, genetic, and experimental evidence prioritised **CSK**, **RUFY1**, and **IDUA** as candidate PD genes. These genes were supported by predicted CRE-gene and TF-gene interactions, together with independent experimental evidence, enabling the generation of testable hypotheses regarding disease-associated regulatory dysfunction.

In AD, we identified candidate CREs and TFs associated with 141 disease-relevant genes. Five genes, **ZBTB16**, **DYNC1L1**, **PTK2B**, **SP1**, and **VEGFA**, were prioritised based on support from both EPD-validated CRE-gene associations and RegNetwork-supported TF-gene interactions. Among these, **SP1** emerged as a prominent regulatory hub, with predicted regulatory relationships involving 35 AD-associated target genes.

Notably, members of the SP family of transcription factors, particularly **SP1**, were implicated in the regulation of genes associated with both PD and AD, suggesting the existence of shared regulatory pathways across neurodegenerative diseases. These pathways converge on biological processes including protein homeostasis and endosomal trafficking, whose disruption may contribute to the accumulation and impaired clearance of toxic misfolded proteins. Collectively, our study demonstrates the value of cell-type-specific GRNs for linking genetic risk to regulatory mechanisms and for prioritising candidate genes and pathways for mechanistic investigation in neurodegeneration.

## 1. Introduction

Precise regulation of gene expression is essential for maintaining cellular identity and function. Transcription is controlled through coordinated interactions between transcription factors (TFs) and cis-regulatory elements (CREs), including promoters and enhancers, which collectively determine the spatial and temporal patterns of gene expression across cell types.^1^ Because individual genes are often regulated by multiple TFs and distal regulatory elements, gene expression is best understood within the context of interconnected regulatory networks rather than isolated regulatory interactions.^2^

Recent advances in single-cell transcriptomic and epigenomic technologies have enabled detailed characterisation of cellular heterogeneity within the human brain. Although thousands of cell type-specific regulatory elements and hundreds of disease-associated risk loci have been identified, it remains challenging to determine which transcription factors, regulatory elements and target genes mediate the effects of genetic risk variants in specific brain cell populations. Single-cell multiomic approaches that simultaneously measure chromatin accessibility and gene expression provide an opportunity to identify the regulatory mechanisms underlying cell type-specific transcriptional programmes. These datasets facilitate the construction of Gene Regulatory Networks (GRNs), which integrate TFs, CREs and target genes into coherent frameworks that describe how gene expression is controlled within individual cell populations. Unlike conventional transcriptomic analyses, GRNs provide mechanistic insight into the upstream regulatory processes that drive transcriptional variation.

Understanding these regulatory mechanisms is particularly important in neurodegenerative disease. Parkinson’s disease (PD) and Alzheimer’s disease (AD) are characterised by widespread alterations in gene expression involving pathways associated with protein homeostasis, lysosomal and mitochondrial function, neuroinflammation and synaptic maintenance.^3^ However, the regulatory processes responsible for these transcriptional changes remain poorly understood. Altered TF activity, changes in chromatin accessibility and disruption of enhancer function may all contribute to disease-associated transcriptional dysregulation, yet their relationships to disease-relevant genes remain incompletely defined.

Genetic studies further support an important role for gene regulation in neurodegeneration. Genome-wide association studies (GWAS) have identified hundreds of risk loci for both PD and AD, the majority of which lie within non-coding regions of the genome. Increasing evidence suggests that many of these variants influence disease susceptibility by modifying regulatory element activity, altering TF binding, or perturbing chromatin organisation rather than by directly affecting protein-coding sequences.^4^ A major challenge, therefore, lies in linking non-coding genetic variation to its target genes and cellular consequences. Cell type-specific GRNs provide a powerful framework for addressing this challenge by connecting regulatory elements, transcriptional regulators and target genes within biologically interpretable networks.

In this study, we constructed enhancer-based GRNs from human brain single-nucleus multiomic data generated by the NIH to define the regulatory architecture of major neuronal cell populations.^5^ By integrating chromatin accessibility and gene expression data, we identified regulatory interactions linking TFs, CREs and their target genes. We then incorporated PD-associated differentially expressed genes and AD-associated target genes to identify disease-relevant regulatory networks and examine the regulatory pathways underlying disease-associated transcriptional changes.^6,7^ Finally, we mapped PD-associated and AD-associated genetic variants onto these networks and used AlphaGenome to predict their potential effects on regulatory activity and gene expression.^8,9,10^ Together, these analyses provide a framework for linking non-coding genetic variation to regulatory mechanisms and cellular pathways implicated in neurodegenerative disease.

## 2. Methodology

### 2.1 Gene Regulatory Network Construction

Single-nucleus multiomic data were obtained from the NIH dataset.^5^ Analyses were restricted to individuals aged 40-64 years and included 144 samples from the HBCC (Black/African American) and UMARY (White/Caucasian) brain banks (Fig. 1A). Cells were classified according to NIH annotations as excitatory neurons, inhibitory neurons, oligodendrocytes, oligodendrocyte precursor cells (OPCs), microglia, astrocytes, and vascular cells. For each cell type, profiles were aggregated into pseudobulk datasets, retaining only samples containing >25 cells.

Cell type-specific enhancer gene regulatory networks (eGRNs) were inferred using GRaNIE (Gene Regulatory Network Inference Including Enhancers; version 1.14.0).^11^ Pseudobulk chromatin accessibility, gene expression, and transcription factor (TF) expression data were integrated to identify regulatory relationships among TFs, cis-regulatory elements (CREs), and target genes. Analyses were restricted to autosomes and sex chromosomes.

To reduce noise while retaining informative features, minimum normalised mean thresholds for chromatin accessibility and gene expression were evaluated during parameter optimisation. A threshold of 0.02 was selected for both modalities and used for network construction. Quality control was performed using principal component analysis of raw and normalised chromatin accessibility and gene expression matrices.

Transcription factor binding site (TFBS) annotations were generated by intersecting accessible chromatin peaks with motifs from the H12INVIVO (version 12) database,^12^ derived from HOCOMOCO. TF-enhancer interactions were inferred from correlations between TF expression and enhancer accessibility and retained using the default GRaNIE significance threshold. Activity-regulation analysis was performed to classify TFs as putative activators or repressors.

Enhancer-gene associations were identified using genomic proximity and co-expression. CREs were assigned to genes located within 10 kb, prioritising high-confidence promoter-proximal regulatory interactions. TF-gene, TF-enhancer, and enhancer-gene relationships were subsequently integrated into cell type-specific regulatory networks. Statistical significance was assessed using Benjamini-Hochberg false discovery rate (FDR) correction, with an adjusted P-value threshold of 0.01 applied to enhancer-gene associations. Only interactions supported by significant TF-enhancer, enhancer-gene, and TF-gene relationships were considered.

Network visualisation and downstream analyses were performed using GRaNIE together with the R packages igraph (v2.3.3), tidygraph (v1.3.1), and ggraph (v2.2.2). Functional enrichment analyses were conducted using Gene Ontology Biological Process (GO-BP) annotations implemented within the GRaNIE framework. An overview of the analytical workflow is shown in Fig. 1B.

### 2.2 Identification of Disease-Relevant Regulatory Networks

To identify disease-associated regulatory modules, PD-associated and AD-associated genetic variants were intersected with CREs identified within the inferred networks.^8,9^ Disease-relevant genes were subsequently mapped onto the GRNs. AD-associated genes were obtained from the Agora Alzheimer’s Disease Knowledge Portal,^7^ including genes implicated through transcriptomic and differential expression studies. PD-associated differentially expressed genes were similarly incorporated to identify PD-relevant regulatory networks and regulatory interactions.^6^

### 2.3 Validation of Regulatory Interactions

#### 2.3.1 CRE-Gene Associations

Experimentally supported CRE-gene associations were obtained from the Eukaryotic Promoter Database (EPDnew).^13^ These interactions were compared with predicted CRE-gene relationships identified within the inferred GRNs to assess concordance with experimentally validated regulatory interactions.

#### 2.3.2 TF-Gene Associations

Known TF-gene regulatory interactions were obtained from RegNetwork (version 2.0),^14^ which integrates experimentally validated and computationally predicted regulatory relationships. Predicted TF-gene interactions from the GRNs were compared with RegNetwork annotations, and an interaction was considered concordant when the same TF was linked to the same target gene in both datasets.

### 2.4 Functional Assessment of Disease Variants

The functional effects of PD-associated variants and variants in linkage disequilibrium with PD risk loci were evaluated using AlphaGenome.^10^ Variants located within disease-associated CREs were assessed for their predicted impact on regulatory activity and expression of linked target genes. Variants predicted to alter target gene expression by >10% relative to the reference sequence were considered potentially functional.

### 2.5 Candidate Gene Prioritisation

Candidate genes were prioritised using an integrative framework incorporating: (i) participation in disease-associated regulatory networks; (ii) support for predicted CRE-gene interactions from EPD; (iii) support for TF-gene interactions from RegNetwork; (iv) overlap with PD- or AD-associated genetic variants; and (v) evidence of disease-associated differential expression. Genes supported by multiple lines of evidence were prioritised as candidates with potential mechanistic relevance to neurodegenerative disease.

**Figure 1.**
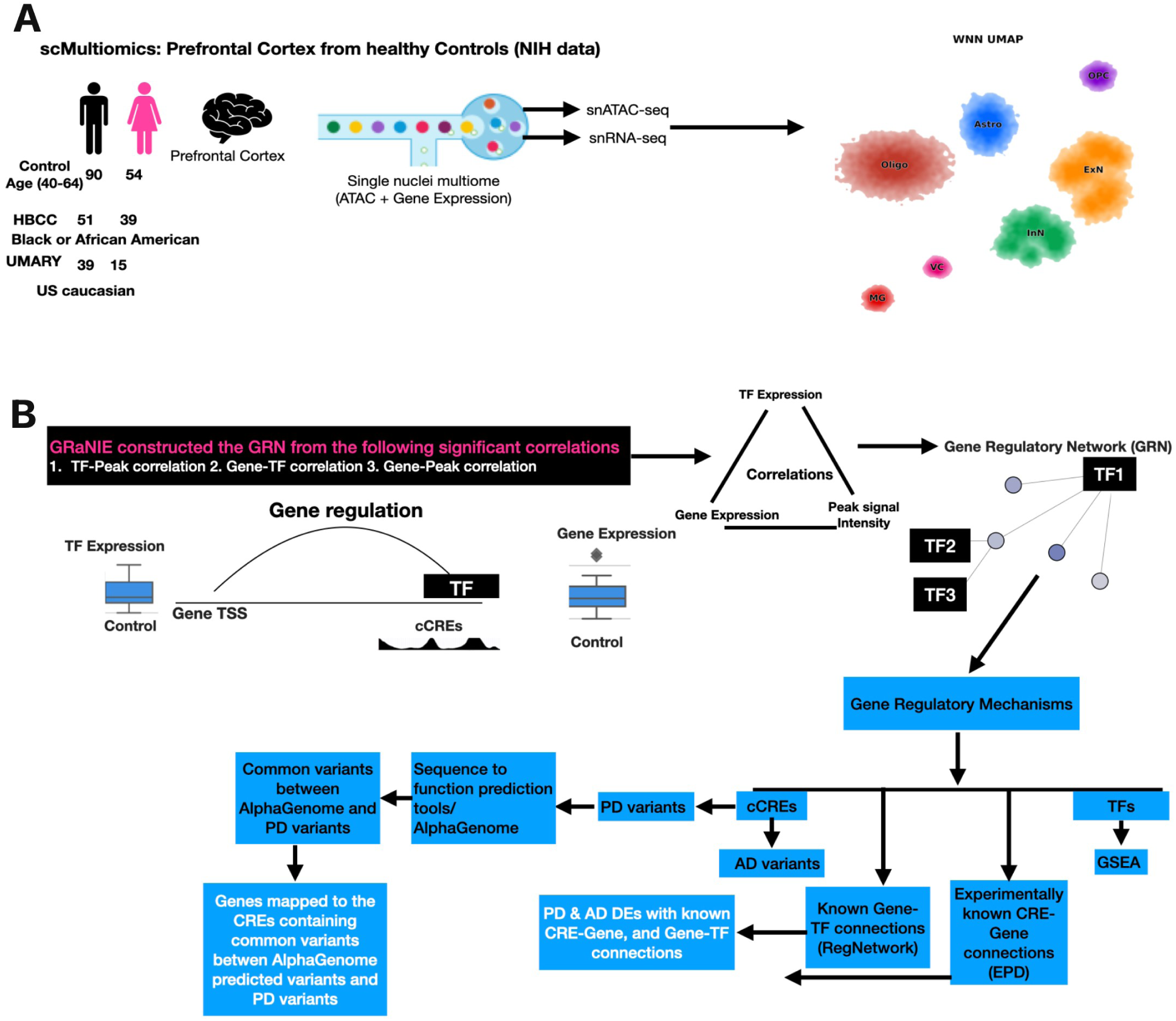
Schematic overview of the dataset and analytical workflow. **(A)** The single-nucleus multiome dataset comprising 144 prefrontal cortex samples from the HBCC and UMARY cohorts. The UMAP (synthetic) illustrates the distribution of major brain cell populations identified across the dataset. **(B)** Single-nucleus multiome data were used to construct an excitatory-neuron gene regulatory network linking TFs and CREs to target genes. Predicted interactions were validated using EPD and RegNetwork and integrated with PD and AD genetic and transcriptomic data to prioritise candidate disease-associated regulatory mechanisms.

## 3. Results

### 3.1 Construction of Cell-Type-Specific Gene Regulatory Networks

#### NIH multiome dataset and cohort selection

We analysed a publicly available human prefrontal cortex single nucleus multiome dataset generated by the NIH comprising approximately 1.5 million nuclei from 357 post-mortem brains.^5^ To reduce heterogeneity and maximise the detection of regulatory interactions, analyses were restricted to individuals aged 40-64 years from two brain banks. The final dataset contained 540,882 nuclei from 139 brains spanning seven major brain cell populations (Supplementary Table 1).

Gene regulatory networks (GRNs) were initially constructed independently for the 40-64 and ≥65-year age groups. Networks derived from the younger cohort consistently contained substantially more significant regulatory interactions than those generated from the older cohort. The reduced network complexity observed in the ≥65-year cohort may reflect longer post-mortem intervals (Supplementary Fig. 1) and age-associated changes in chromatin accessibility and transcriptional regulation. Because the 40-64-year cohort generated markedly greater network connectivity (Supplementary Table 2), all subsequent analyses focused on this group.

#### Comparison of GRNs across brain cell types

GRNs were inferred separately for excitatory neurons, inhibitory neurons, astrocytes, oligodendrocytes, oligodendrocyte precursor cells (OPCs), microglia and vascular cells. Excitatory neurons produced by far the largest network, comprising 31,300 significant interactions linking 50 transcription factors (TFs) and 6,737 candidate cis-regulatory elements (CREs) to 7,024 target genes (Supplementary Data). In comparison, inhibitory neurons contained 1,936 interactions, while all remaining cell types generated substantially smaller networks.

The greater network complexity observed in excitatory neurons may reflect a combination of increased cell abundance, greater statistical power and stronger coordination between chromatin accessibility and transcriptional activity. Given its substantially higher connectivity and coverage, the excitatory-neuron network was selected for all downstream analyses.

### 3.2 Correlation Structure Supporting Network Inference

GRNs were inferred by integrating three classes of significant associations: CRE-gene, TF-CRE and TF-gene relationships (Fig. 2A and B).

CRE-gene correlations ranged from approximately 0.22 to 0.80, with a median correlation coefficient of 0.484. These moderate correlations are consistent with the multifactorial nature of gene regulation, in which individual genes are typically influenced by multiple regulatory elements and transcription factors.^15^

TF-CRE associations showed median correlations of approximately 0.56, indicating coordinated variation between transcription factor expression and chromatin accessibility.

The strongest associations were observed between TF expression and gene expression, with median correlations approaching 0.736. Although these relationships do not imply direct regulation, they are consistent with coordinated transcriptional programmes operating across samples.^16^

Collectively, these findings demonstrate that network inference was supported by robust and statistically significant relationships between chromatin accessibility, transcription factor expression and gene expression.

**Figure 2.**
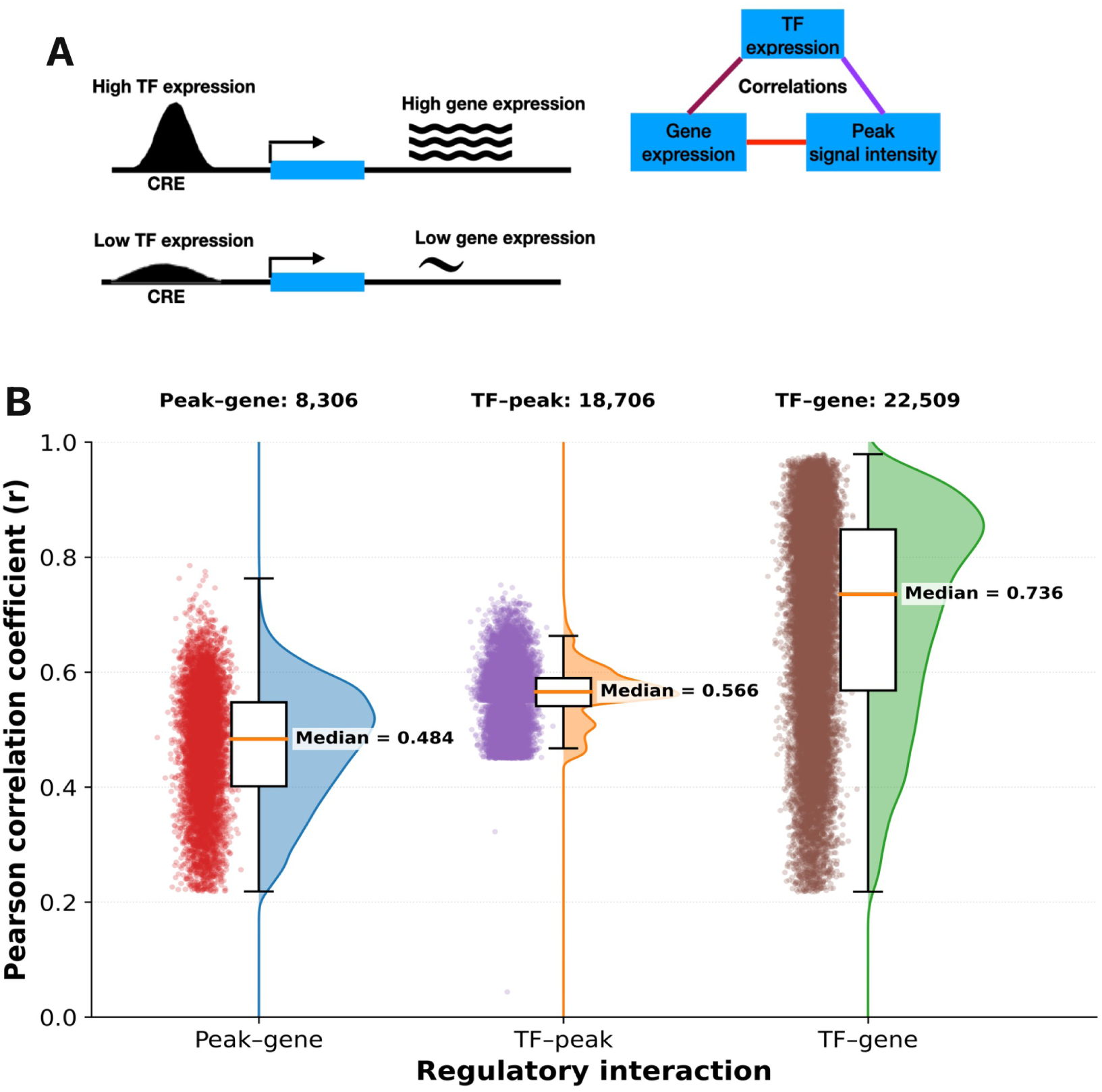
Overview of GRN construction and correlation distributions across GRN connections. **(A)** Coordinated variation in TF expression, CRE accessibility, and target gene expression across donors was used to infer TF-CRE-gene regulatory relationships. **(B)** Correlation distributions for inferred CRE-gene and TF-gene interactions. CRE-gene associations showed a median correlation coefficient of 0.484, while TF-gene associations showed a median correlation coefficient of 0.736, supporting the robustness of the inferred regulatory network.

### 3.3 Architecture of the Excitatory-Neuron Gene Regulatory Network

The excitatory-neuron GRN revealed an extensive and highly interconnected regulatory architecture linking TFs, CREs and target genes. Individual genes were frequently associated with multiple CREs, while individual CREs often interacted with multiple TFs, indicating widespread combinatorial regulation.

Several transcription factors occupied highly connected positions within the network, including KLF7, KMT2A and SP3, suggesting potential roles as regulatory hubs. For example, the gene MEF2C-AS2 was associated with seven distinct CREs, each linked to multiple TFs (Fig. 3A).

To illustrate these relationships, we examined CTDNEP1, which was associated with five CREs, including one promoter-proximal element and four distal regulatory regions. Accessibility of each CRE correlated with CTDNEP1 expression across samples. All five CREs overlapped regions enriched for H3K27ac and evolutionary conservation, providing independent support for their regulatory potential (Fig. 3B and C).

Functional enrichment analysis demonstrated that genes represented within the GRN were enriched for biological processes including cytoplasmic translation and response to unfolded protein, indicating that the inferred network captures pathways relevant to neuronal homeostasis and proteostasis (Fig. 3D).

Together, these observations indicate that transcriptional regulation in excitatory neurons is highly combinatorial and is mediated through interconnected networks of TFs and regulatory elements.

**Figure 3.**
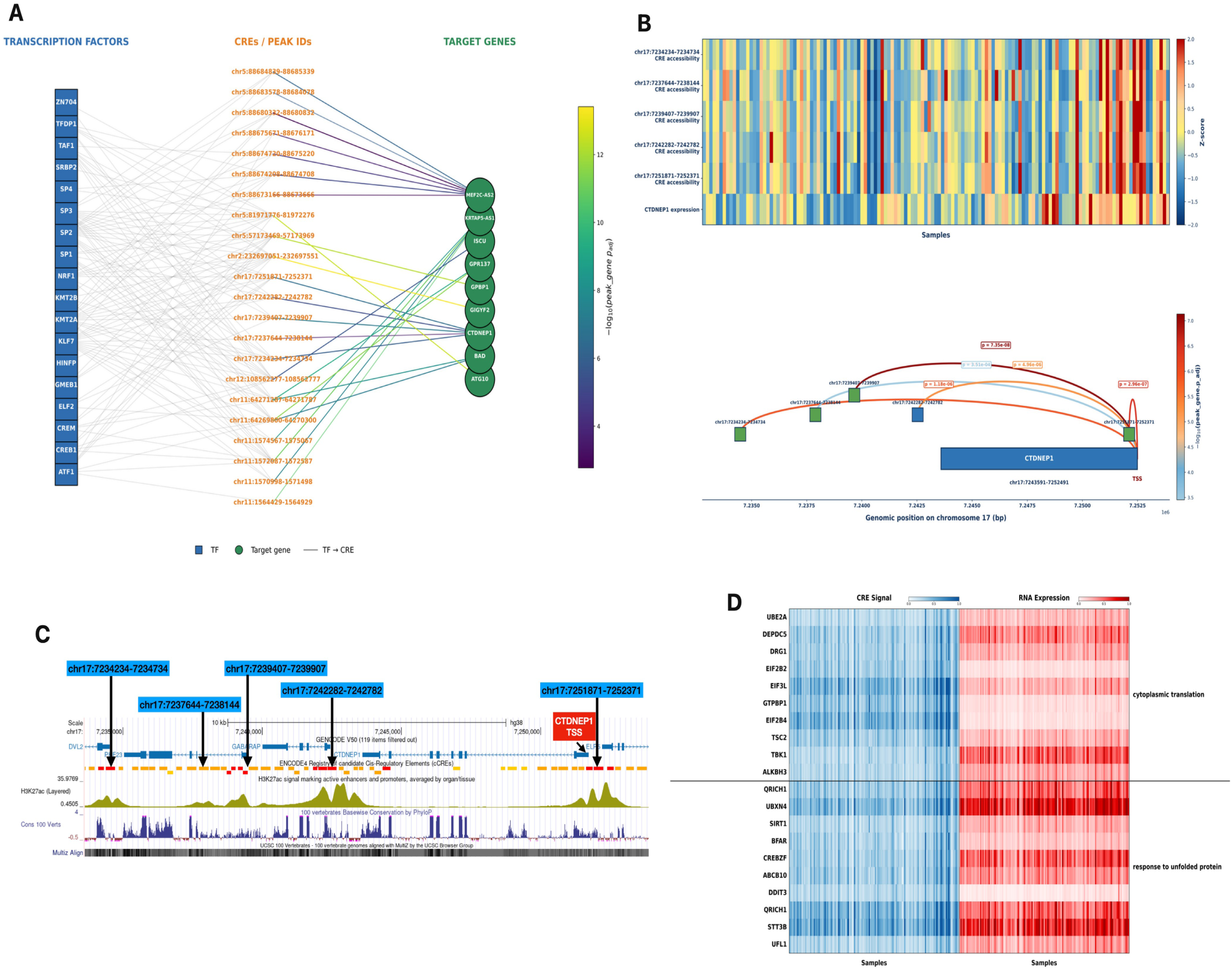
Representative subnetwork of the excitatory-neuron GRN. **(A)** Nodes represent TFs, CREs, and target genes, and edges indicate significant TF-CRE and CRE-gene associations. Edge colour reflects the strength of the CRE-gene association. **(B)** Example CRE-gene regulatory relationships for CTDNEP1. Heatmaps show z-score normalised accessibility of five candidate CREs and expression of CTDNEP1 across samples. One CRE overlaps the promoter region and four represent distal regulatory elements. Adjusted *P*-values indicate the significance of the inferred associations. **(C)** Genomic context of candidate CREs associated with CTDNEP1. Predicted CREs are shown relative to H3K27ac enrichment and evolutionary conservation tracks. **(D)** Representative CRE-gene associations from enriched GO-BP pathways. Examples are shown for cytoplasmic translation and response to unfolded protein. The heatmaps display CRE accessibility and corresponding target gene expression across samples.

### 3.4 Structural Properties of Regulatory Interactions

To characterise network topology, we examined the distributions of TF-CRE, CRE-gene and gene-CRE relationships.

Most CREs were associated with relatively few TFs, with a median of two TFs per CRE, although a subset of CREs exhibited substantially higher connectivity. Similarly, many genes were associated with multiple CREs, while some CREs were linked to more than one gene, indicating that many-to-many regulatory relationships are common (Fig. 4A-C).

Analysis of genomic distances revealed that 3,749 of 8,306 CRE-gene associations (45%) occurred within approximately 170 bp of transcription start sites (Fig. 4D), consistent with promoter-proximal regulation.^17^ The frequency of associations declined with increasing genomic distance, suggesting that promoter-associated interactions constitute a major component of the inferred network.

**Figure 4.**
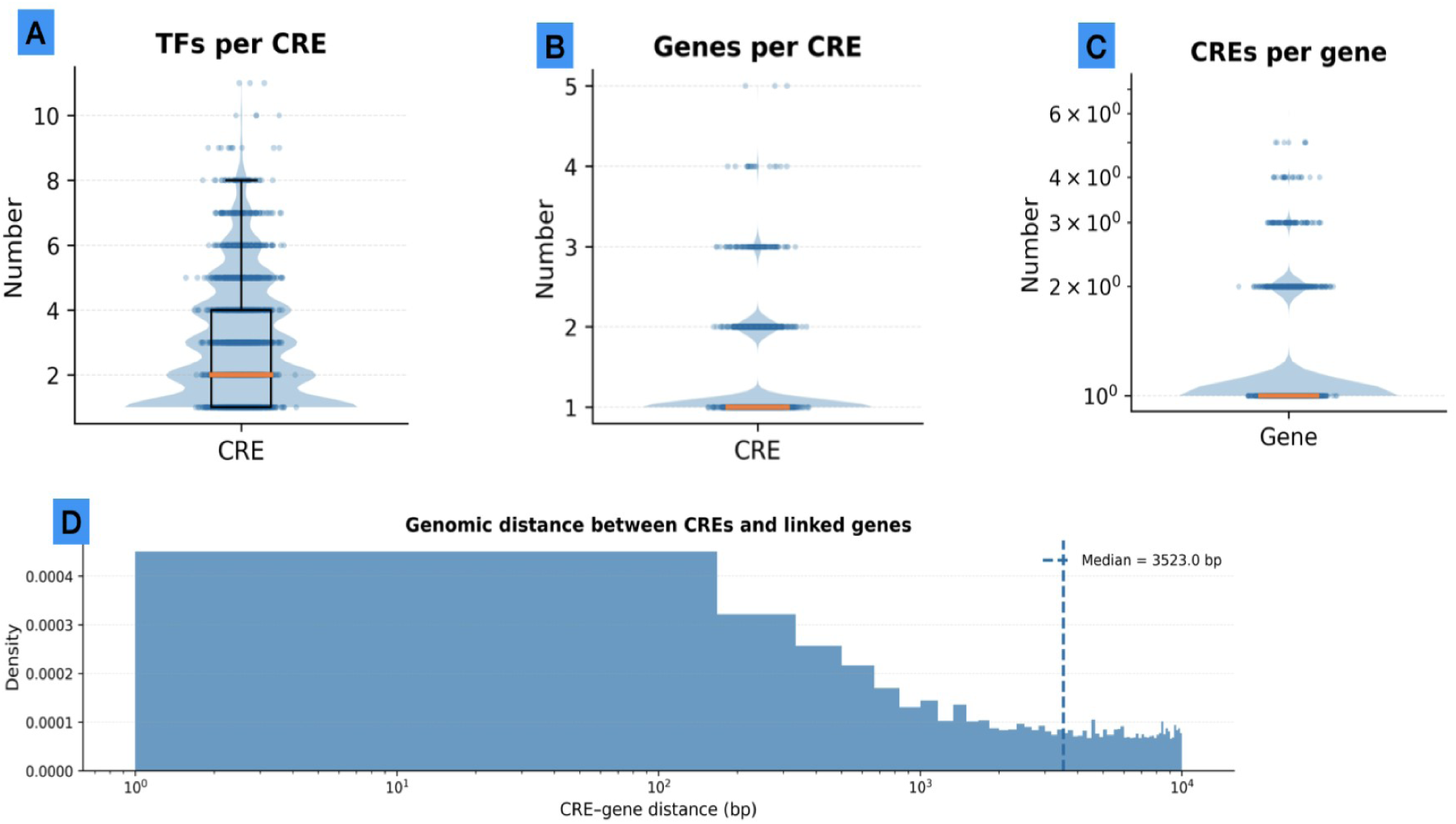
Structural characteristics of the excitatory-neuron gene regulatory network. **(A)** Distribution of transcription factors (TFs) associated with each candidate cis-regulatory element (CRE). **(B)** Distribution of genes associated with each CRE. **(C)** Distribution of CREs associated with each gene. **(D)** Distribution of genomic distances between CREs and their associated genes.

### 3.5 Validation of Predicted Regulatory Interactions CRE-gene associations

Comparison with the Eukaryotic Promoter Database (EPD) demonstrated substantial support for predicted CRE-gene interactions.^13^ Of 8,306 associations identified in the excitatory-neuron GRN, 3,813 (46%) corresponded to promoter-gene relationships documented in EPD. A further 2,515 associations (30%) involved genes represented in EPD but linked to alternative regulatory elements, while 1,978 associations (24%) were not represented in the database (Fig. 5A and B).

**Figure 5.**
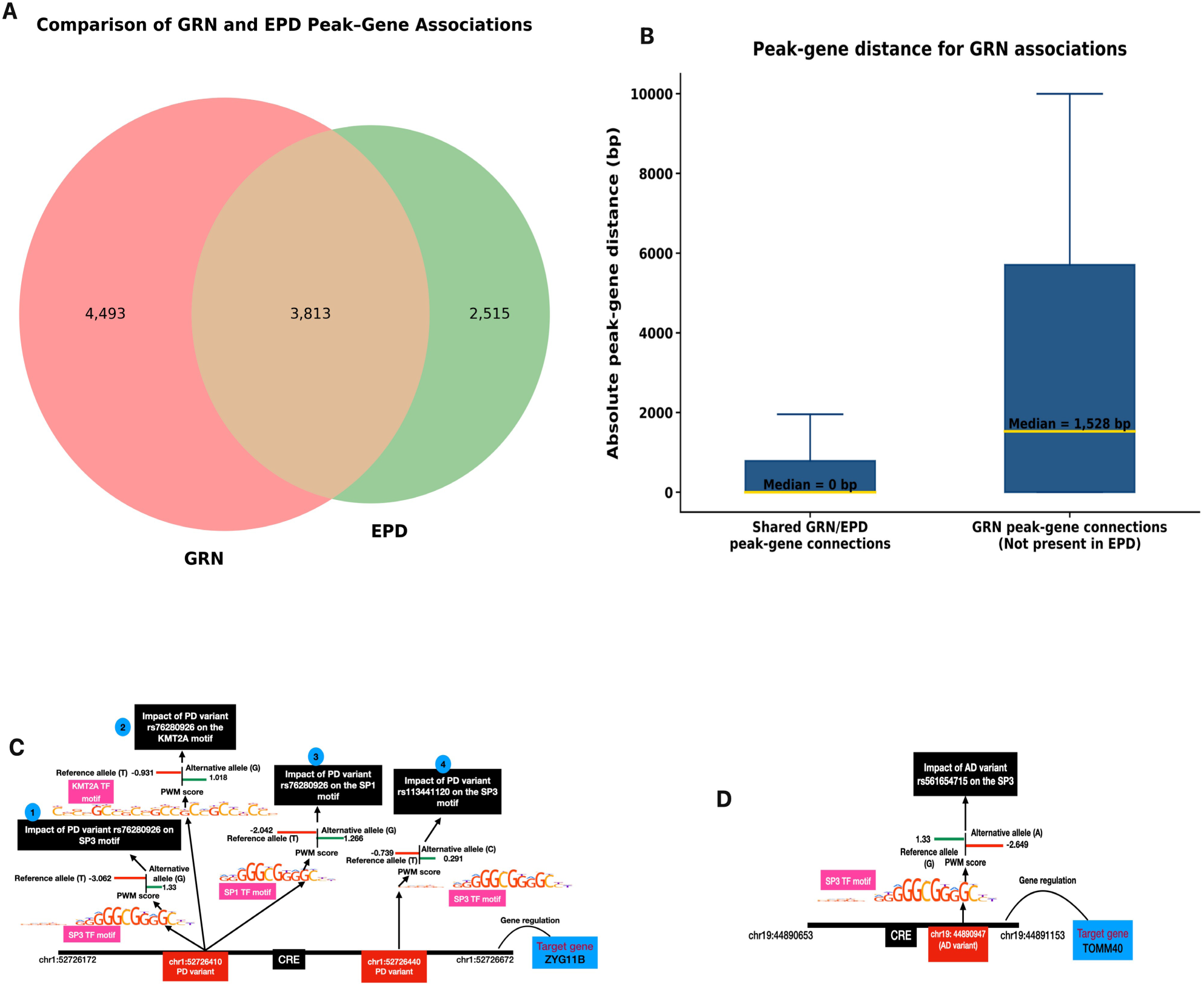
Validation of predicted CRE-gene associations and predicted effect of PD- and AD-associated variants on TF binding. **(A)** Validation of predicted CRE-gene associations using the Eukaryotic Promoter Database (EPD). Of 8,306 CRE-gene associations identified in the excitatory-neuron GRN, 3,813 were supported by EPD annotations, 2,515 involved EPD-represented genes linked to alternative regulatory elements, and 1,978 involved genes not represented in EPD. **(B)** Distribution of distances between candidate CREs and gene transcription start sites (TSSs) for EPD-supported and non-EPD-supported associations. EPD-supported interactions were predominantly promoter-proximal, whereas non-EPD-supported interactions were more frequently distal. **(C)** PD-associated variants overlapping predicted transcription factor binding motifs within a candidate CRE linked to ZYG11B. The variants occur within predicted TF-binding sites, suggesting a potential mechanism by which genetic variation may alter regulatory activity and gene expression. **(D)** Predicted effect of the AD-associated variant rs561654715 on SP3 binding within a candidate CRE linked to TOMM40. PWM analysis predicts reduced binding affinity for the alternative allele.

EPD-supported interactions were predominantly promoter-proximal, whereas associations not represented in EPD generally occurred at greater genomic distances, consistent with putative distal regulatory elements not captured in EPD. Examples of CRE-gene associations supported by EPD and those not supported by EPD are listed in Table 1 and 2 respectively.

**Table 1.**
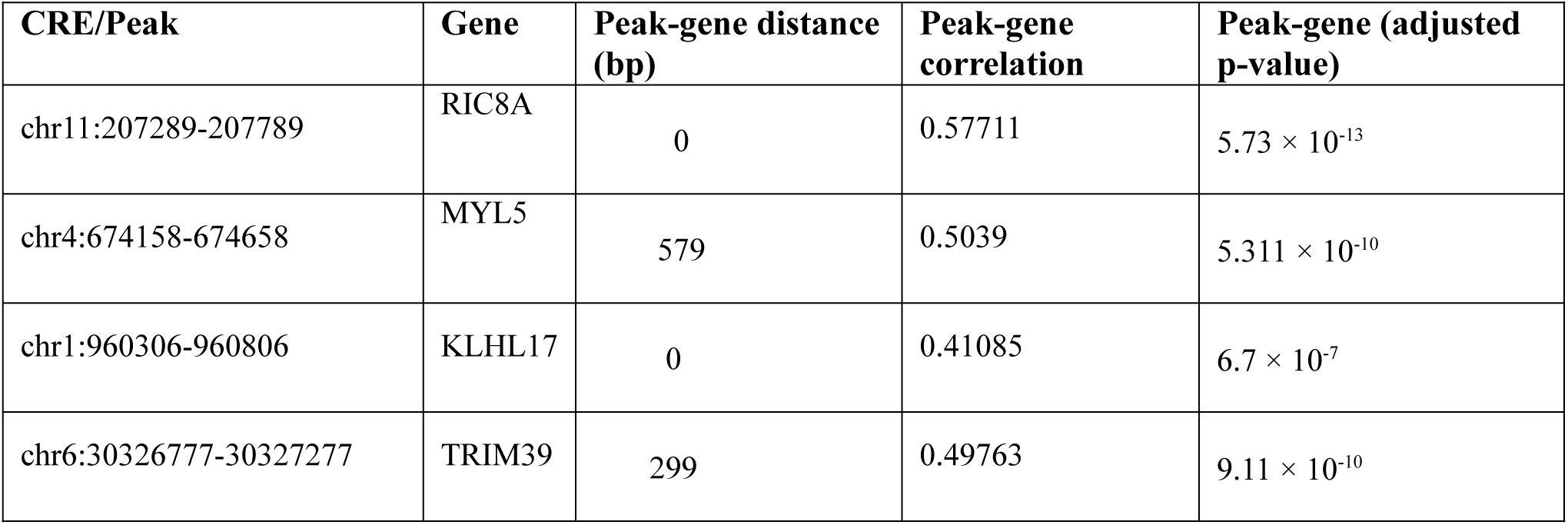
Representative GRN-predicted CRE-gene associations supported by EPD annotations.

| **CRE/Peak** | **Gene** | **Peak-gene distance (bp)** | **Peak-gene correlation** | **Peak-gene (adjusted p-value)** |
|---|---|---|---|---|
| chr11:207289-207789 | RIC8A | 0 | 0.57711 | 5.73 × 10<sup>-13</sup> |
| chr4:674158-674658 | MYL5 | 579 | 0.5039 | 5.311 × 10<sup>-10</sup> |
| chr1:960306-960806 | KLHL17 | 0 | 0.41085 | 6.7 × 10<sup>-7</sup> |
| chr6:30326777-30327277 | TRIM39 | 299 | 0.49763 | 9.11 × 10<sup>-10</sup> |

**Table 2.** Representative CRE-gene associations identified by the GRN that are not represented in EPD.

| **CRE/Peak** | **Gene** | **Peak-gene distance (bp)** | **Peak-gene correlation** | **Peak-gene (adjusted p-value)** |
|---|---|---|---|---|
| chr1:1308072-1308572 | INTS11 | 3013 | 0.54913 | 8.6 × 10<sup>-12</sup> |
| chr1:1273763-1274263 | SCNN1D | 6173 | 0.4229 | 2.97 × 10<sup>-7</sup> |
| chr11:207289-207789 | SIRT3 | 7241 | 0.5151581 | 1.985 × 10<sup>-10</sup> |
| chr4:8428248-8428748 | TRMT44 | 7392 | 0.4549287 | 2.877 × 10<sup>-8</sup> |

#### TF-gene associations

Comparison with RegNetwork identified 506 TF–gene interactions shared with the inferred GRN.^14^ Of these, 310 were also associated with CRE–gene interactions supported by EPD, providing convergent evidence for the predicted regulatory relationships.

Notably, the PD-associated genes CSK and RUFY1 exhibited regulatory associations supported by both independent resources (Supplementary Fig. 3A–C). CSK was linked to CRE (chr15:74781820–74782320) and the transcription factor SP1, while RUFY1 was linked to CRE (chr5:179559364–179559864) and SP1. In both cases, the CRE–gene associations were supported by EPD, whereas the SP1–gene associations were supported by RegNetwork, strengthening confidence in these inferred regulatory connections.

### 3.6 Disease-associated regulatory signals within the GRN

Disease-associated variants intersect predicted regulatory elements mapping disease-associated variants onto excitatory-neuron CREs within the GRN identified 51 Parkinson’s disease (PD)-associated variants overlapping 33 CREs and 14 Alzheimer’s disease (AD)-associated variants overlapping 12 CREs (Supplementary Fig. 4). No CREs overlapped variants associated with both diseases.

Several PD-associated variants intersected predicted transcription factor (TF)-binding motifs, suggesting potential effects on regulatory activity. Notably, two PD-associated variants within a CRE (chr1:52726172–52726672) linked to ZYG11B overlapped predicted binding motifs for SP1, SP3 and KMT2A. Position weight matrix (PWM) analysis predicted allele-dependent changes in TF-binding affinity (Fig. 5C), suggesting a potential mechanism through which PD-associated variation could influence ZYG11B regulation.

Similarly, the AD-associated variant rs561654715 overlapped a predicted SP3-binding motif within a CRE (chr19:44890653–44891153) linked to TOMM40. PWM analysis predicted reduced SP3-binding affinity for the alternative allele (Fig. 5D), suggesting that altered TF binding may contribute to disease-associated regulatory effects.

#### Disease-associated genes are linked to highly connected transcription factors

The excitatory-neuron GRN contained 68 PD-associated differentially expressed genes, comprising 38 upregulated and 30 downregulated genes. Several highly connected TFs, including KLF7, SP1, SP2, SP3 and KMT2A, were linked to genes in both groups (Fig. 6A), implicating these regulators in transcriptional networks associated with PD.

**Figure 6.**
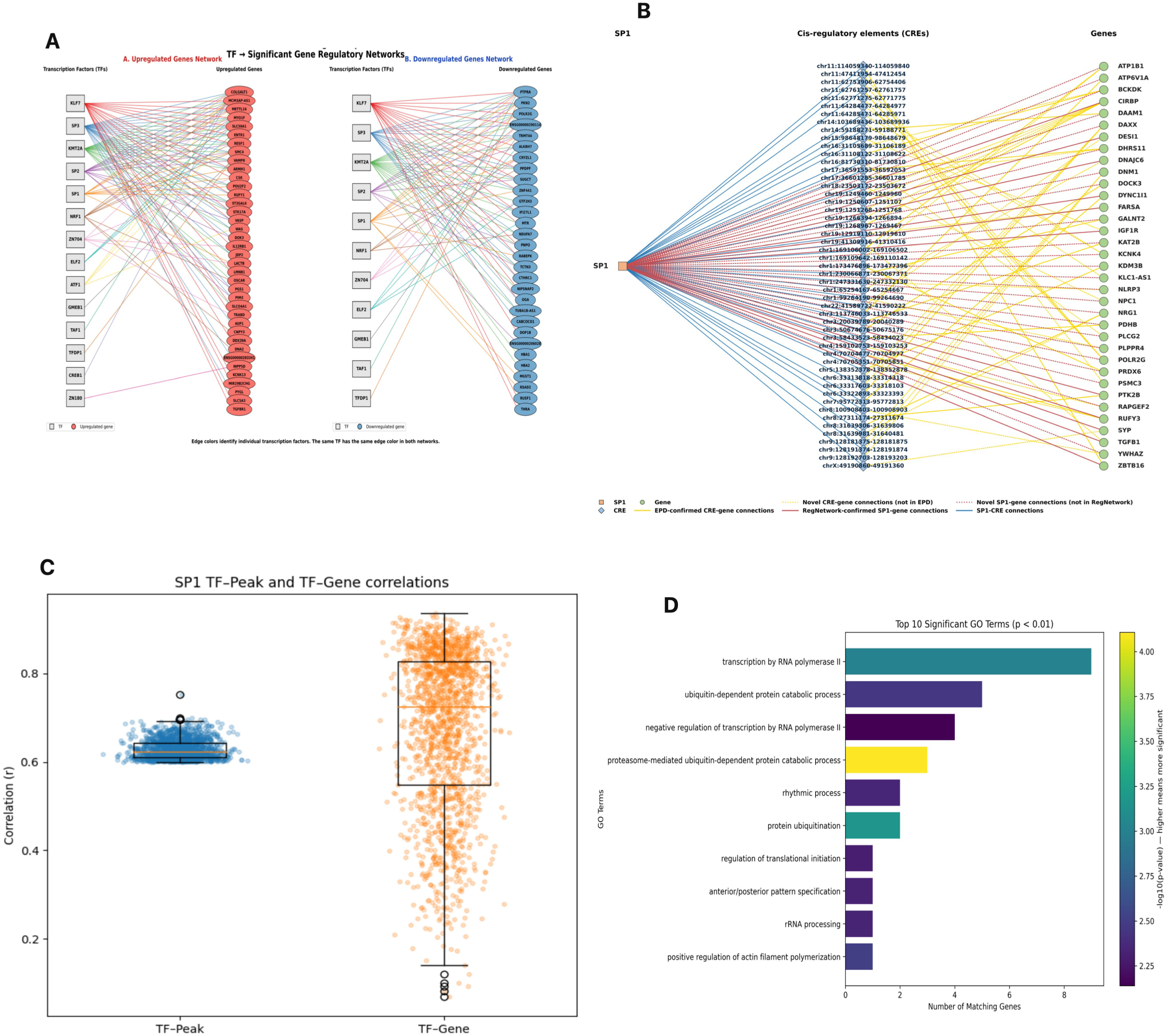
Regulatory network of PD-associated differentially expressed genes and SP1-centered regulatory network of AD-associated genes. (A) PD upregulated and downregulated genes are shown together with their predicted upstream TFs in the excitatory-neuron GRN. Highly connected TFs include KLF7, KMT2A, SP1, SP2, and SP3. (B) SP1-centred regulatory network comprising 35 AD-associated target genes. Red edges indicate RegNetwork supported TF-gene interactions and green edges indicate EPD-supported CRE-gene associations. Dotted red and green edges show novel TF-gene and CRE-gene associations, respectively. Predicted SP1-CRE associations are represented by blue edges. (C) Distribution of SP1-CRE and SP1-gene correlation coefficients across 35 AD-associated target genes. (D) GO-BP enrichment analysis of the 35 AD-associated genes predicted to be regulated by SP1. The top 10 significantly enriched biological processes are shown, with colour indicating enrichment significance.

Of 579 AD-associated target genes curated by the Agora AD Knowledge Portal, 141 were represented within the GRN. Five genes (ZBTB16, DYNC1L1, PTK2B, SP1 and VEGFA) had regulatory associations supported by both EPD and RegNetwork (Supplementary Table 4). Notably, SP1 itself was linked to a CRE (chr12:53379657–53380157) containing a predicted SP3-binding motif, suggesting a potential regulatory relationship between these closely related transcription factors.

#### SP1 emerges as a prominent regulatory hub connecting AD-associated genes

SP1 emerged as a prominent regulatory hub connecting multiple AD-associated genes within the excitatory-neuron GRN. Its 35 predicted targets were enriched for transcriptional regulation and RNA polymerase II-mediated transcription,^18^ consistent with the established role of SP1 in controlling gene expression (Fig. 6B–D, Supplementary Fig. 6). Notably, SP1 was itself an AD-associated target gene and was predicted to be regulated by SP3, suggesting a potential hierarchical relationship within the SP-family regulatory network.

### 3.7 Prioritisation of Candidate PD Genes

To identify candidates for experimental follow-up, we integrated evidence from differential expression analyses, EPD annotations, RegNetwork support, disease-associated variants and AlphaGenome predictions.

Using this framework, CSK, RUFY1 and IDUA emerged as the strongest candidates. CSK and RUFY1 were differentially expressed in PD and were independently supported by both EPD and RegNetwork (Supplementary Fig. 2A and B).

IDUA was prioritised because two PD-associated variants occurred within a predicted regulatory element containing binding sites for KMT2A, SP2 and SP3 (Supplementary Table 3, Supplementary Fig. 3D). Both PWM and AlphaGenome analyses predicted reduced regulatory activity associated with the alternative alleles (Supplementary Table 3).

These findings nominate CSK, RUFY1 and IDUA as high-priority candidates for functional validation and mechanistic investigation in Parkinson’s disease.

## 4. Discussion

Gene regulation underpins neuronal identity and function through coordinated interactions between transcription factors (TFs), cis-regulatory elements (CREs), and their target genes. Disruption of these regulatory processes is increasingly recognised as an important contributor to neurodegenerative disease.^19^ Here, we integrated chromatin accessibility and gene expression data from human brain single-nucleus multiomic datasets to construct cell-type-specific gene regulatory networks (GRNs). The resulting excitatory-neuron network linked 50 TFs, 6,737 candidate CREs to 7,024 predicted target genes, providing a framework for investigating the regulatory architecture of the human brain and its relationship to neurodegenerative disease.

### Regulatory architecture of excitatory neurons

A major finding was the substantially greater network complexity observed in excitatory neurons compared with other brain cell populations. The inferred network revealed extensive many-to-many relationships between TFs, CREs and target genes, consistent with current models of combinatorial gene regulation in which transcriptional outputs are determined by multiple interacting regulatory inputs rather than individual TF-gene pairs.^20^

Nearly half of all CRE-gene associations occurred close to transcription start sites, indicating that promoter-associated regulation remains a major component of neuronal transcriptional control. At the same time, a substantial proportion of associations involved more distal regulatory elements, highlighting the potential contribution of enhancer-mediated regulation. Together, these findings emphasise the complexity of neuronal gene regulation and illustrate the value of integrating chromatin accessibility and transcriptional data to reconstruct regulatory networks.

Several observations support the biological validity of the inferred GRN. Almost half of predicted CRE-gene associations were supported by annotations in the Eukaryotic Promoter Database, while over 500 TF-gene interactions were independently supported by RegNetwork. Although existing regulatory databases remain incomplete, particularly for human brain tissue, these results indicate that the network recovers many known regulatory relationships while identifying additional candidate interactions.

### Linking genetic risk variants to regulatory mechanisms

A major challenge in neurodegenerative disease genetics is understanding how non-coding risk variants influence cellular function. Most genetic risk loci identified through genome-wide association studies lie outside protein-coding regions and are therefore difficult to interpret mechanistically.^21,22^

By integrating genetic and regulatory information, we identified PD- and AD-associated variants that overlap candidate CREs within the excitatory-neuron network. Several variants occurred within predicted TF-binding motifs, suggesting potential effects on transcriptional regulation. For example, PD-associated variants within a ZYG11B-linked CRE were predicted to alter binding sites for SP1, SP3 and KMT2A, while an AD-associated variant within a TOMM40-associated CRE was predicted to affect SP3 binding. Although these predictions require experimental validation, they demonstrate how GRNs can be used to connect disease-associated variants to specific regulatory elements, transcription factors and target genes.

### Disease-associated transcriptional networks

Integration of disease-associated gene sets further demonstrated the utility of the network framework. Sixty-eight PD-associated differentially expressed genes and 141 AD-associated genes were represented within the excitatory-neuron GRN, allowing disease-related transcriptional changes to be placed within a broader regulatory context.

Among AD-associated target genes, five (ZBTB16, DYNC1L1, PTK2B, SP1 and VEGFA) were supported by both EPD and RegNetwork (Supplementary Table 4), providing independent support for their predicted regulatory relationships. More broadly, the network links disease-associated genes to candidate TFs and CREs, generating experimentally testable hypotheses regarding the mechanisms underlying disease-associated transcriptional dysregulation.

### SP-family transcription factors as candidate regulatory hubs

One of the most consistent findings was the prominent role of SP-family transcription factors in both PD and AD, particularly SP1, SP2 and SP3. These factors occupied highly connected positions within the network, were linked to numerous PD-associated differentially expressed genes, and were implicated in regulatory interactions involving disease-associated variants.

SP1 was of particular interest because it was represented among the AD-associated genes supported by both EPD and RegNetwork and was predicted to regulate 35 AD-associated target genes. SP1 has previously been implicated in the regulation of genes involved in amyloid processing, neuroinflammation and neuronal survival, supporting the biological plausibility of these observations.^18, 23^ Collectively, these findings suggest that SP-family transcription factors may function as central regulators within excitatory neuron regulatory networks and disruption of these regulatory networks may therefore link to neurodegenerative diseases.

However, it is important to recognise that TF expression does not necessarily reflect TF activity. Regulatory function is influenced by chromatin accessibility, cofactor availability and post-translational modification. Consequently, the interactions identified here should be viewed as candidate regulatory relationships rather than direct evidence of transcriptional control.

### Prioritisation of candidate Parkinson’s disease genes

Integration of regulatory, genetic and transcriptomic evidence prioritised several candidate genes potentially relevant to PD pathogenesis. CSK and RUFY1 emerged through convergent evidence from differential expression in PD and independently supported regulatory associations. Both genes were linked to candidate CREs and the transcription factor SP1, with CRE–gene and TF–gene associations supported by EPD and RegNetwork, respectively.

These candidates also have biological functions relevant to PD. CSK encodes a negative regulator of Src-family kinases, which participate in synaptic signalling, neuroinflammation and α-synuclein biology.^24,25^ RUFY1 is involved in Rab GTPase-mediated endosomal trafficking, a pathway increasingly implicated in PD pathogenesis.^26^ Although their contributions to PD remain uncertain, the convergence of regulatory, transcriptomic and biological evidence identifies both genes as candidates for functional investigation.

IDUA was prioritised through a distinct, variant-centred approach. Two PD-associated variants overlapped TF-binding sites within a candidate CRE linked to IDUA, with AlphaGenome and PWM analyses predicting variant-associated changes in regulatory features and TF-binding potential, respectively. Given the established involvement of lysosomal dysfunction in PD,^27^ these findings suggest a possible mechanism through which non-coding genetic variation could influence IDUA expression and lysosomal pathways. However, the predicted regulatory effects and their consequences for IDUA expression require experimental validation.

Together, these findings illustrate how cell-type-specific GRNs can integrate complementary evidence to prioritise disease-relevant genes and generate testable hypotheses linking genetic variation, transcriptional regulation and biological function.

### Limitations and future directions

Several limitations should be considered. First, the inferred regulatory relationships are based on statistical associations and do not establish causality. Second, TF–gene interactions were inferred from gene expression and chromatin accessibility rather than direct measurements of TF binding. Third, the network was derived from non-diseased brain tissue and may not fully represent regulatory changes associated with neurodegeneration. Finally, incomplete coverage of existing regulatory databases limits the independent assessment of predicted interactions.

Future studies integrating disease-specific single-cell multiomic data, chromatin conformation information and targeted functional perturbations will be essential to refine these regulatory predictions, establish causal relationships and determine their relevance to disease mechanisms.

Furthermore, the assignment of candidate CREs to target genes remains predictive, particularly for distal regulatory elements, and requires validation through chromatin interaction or functional perturbation studies.

## 5. Conclusion

We constructed a large-scale excitatory-neuron gene regulatory network integrating chromatin accessibility and gene expression to characterise transcriptional regulation in the human brain. The network recovered known regulatory interactions and identified thousands of additional candidate CRE–gene associations. Integration with PD and AD genetic and transcriptomic data highlighted potentially disease-relevant regulatory relationships, including prominent roles for SP-family transcription factors, particularly SP1. Distinct lines of evidence prioritised CSK, RUFY1 and IDUA as candidate PD genes and suggested regulatory mechanisms for experimental investigation. Together, these findings demonstrate the potential of cell-type-specific GRNs to connect non-coding genetic variation and transcriptional dysregulation with candidate molecular mechanisms underlying neurodegeneration.

## Resource availability Lead contact

Further information and requests for resources and additional results should be directed to and will be fulfilled by the lead contact, Prof. Nicholas Wood (n.wood{at}ucl.ac.uk)

## Supplementary Material

Supplementary Data: All excitatory neuron GRN connections are available on Zenodo (https://doi.org/10.5281/zenodo.25042103).

Supplementary Document: Supplementary material, including supplementary Figures and Tables

## Acknowledgements

This research was funded by Aligning Science Across Parkinson’s [Grant number: ASAP-000509] through the Michael J. Fox Foundation for Parkinson’s Research (MJFF).

## Funder Information Decalred

Aligning Science Across Parkinson’s, ASAP -000509

## References

1. Fuxman Bass JI. Understanding the logic and grammar of cis-regulatory elements. Nat Rev Genet. 2025;26(10):665. doi:10.1038/s41576-025-00847-w

2. Ray-Jones H, Spivakov M. Transcriptional enhancers and their communication with gene promoters. Cell Mol Life Sci. 2021;78(19-20):6453–6485. doi:10.1007/s00018-021-03903-w

3. Shwab EK, Gingerich DC, Man Z, et al. Single-nucleus multi-omics of Parkinson’s disease reveals a glutamatergic neuronal subtype susceptible to gene dysregulation via alteration of transcriptional networks. Acta Neuropathol Commun. 2024;12(1):111. Published 2024 Jul 2. doi:10.1186/s40478-024-01803-1

4. Voss TC, Hager GL. Dynamic regulation of transcriptional states by chromatin and transcription factors. Nat Rev Genet. 2014;15(2):69–81. doi:10.1038/nrg3623

5. Catching A, Weller CA, Hu F, et al. Single-nucleus multiome analysis in the human prefrontal cortex identifies gene expression and cis-regulatory elements associated with aging. Cell Rep. 2026;45(3):117110. doi:10.1016/j.celrep.2026.117110

6. Evans JR, Grant-Peters M, Beckwith JS, et al. Microglial activation and alpha-synuclein oligomers drive the early inflammatory phase of Parkinson’s disease. BioRxiv. Preprint posted August 28, 2025. doi:10.1101/2025.08.25.671921

7. Varma S, Heath LM, Malenfant J, et al. AD Knowledge Portal, ELITE Portal and Agora: Resources that empower the research community to find, access, and re-use data and tools related to dementia and ageing. Alzheimers Dement. 2025;21(Suppl 1):e101428. Published 2025 Dec 23. doi:10.1002/alz70855_101428

8. Leonard HL; Global Parkinson’s Genetics Program (GP2). Novel Parkinson’s Disease Genetic Risk Factors Within and Across European Populations. Preprint.*medRxiv*. 2025;2025.03.14.24319455. Published 2025 Mar 17. doi:10.1101/2025.03.14.24319455

9. Sollis E, Mosaku A, Abid A, et al. The NHGRI-EBI GWAS Catalog: knowledgebase and deposition resource. Nucleic Acids Res. 2023;51(D1):D977–D985. doi:10.1093/nar/gkac1010

10. Avsec Ž, Latysheva N, Cheng J, et al. Advancing regulatory variant effect prediction with AlphaGenome. Nature. 2026;649(8099):1206–1218. doi:10.1038/s41586-025-10014-0

11. Kamal A, Arnold C, Claringbould A, et al. GRaNIE and GRaNPA: inference and evaluation of enhancer-mediated gene regulatory networks. Mol Syst Biol. 2023;19(6):e11627. doi:10.15252/msb.202311627

12. Vorontsov IE, Eliseeva IA, Zinkevich A, et al. HOCOMOCO in 2024: a rebuild of the curated collection of binding models for human and mouse transcription factors. Nucleic Acids Res. 2024;52(D1):D154–D163. doi:10.1093/nar/gkad1077

13. Meylan P, Dreos R, Ambrosini G, Groux R, Bucher P. EPD in 2020: enhanced data visualization and extension to ncRNA promoters. Nucleic Acids Res. 2020;48(D1):D65–D69. doi:10.1093/nar/gkz1014

14. Li B, Wang C, Wang Y, Li P, Liu ZP. RegNetwork 2025: an integrative data repository for gene regulatory networks in human and mouse. Nucleic Acids Res. 2026;54(D1):D1234–D1241. doi:10.1093/nar/gkaf779

15. Gerstein MB, Kundaje A, Hariharan M, et al. Architecture of the human regulatory network derived from ENCODE data. Nature. 2012;489(7414):91–100. doi:10.1038/nature11245

16. Kim D, Tran A, Kim HJ, Lin Y, Yang JYH, Yang P. Gene regulatory network reconstruction: harnessing the power of single-cell multi-omic data. NPJ Syst Biol Appl. 2023;9(1):51. Published 2023 Oct 19. doi:10.1038/s41540-023-00312-6

17. FANTOM Consortium and the RIKEN PMI and CLST (DGT), Forrest AR, Kawaji H, et al. A promoter-level mammalian expression atlas. Nature. 2014; 507(7493):462–470. doi:10.1038/nature13182

18. Lv Z, Liu X, Huang Q, Liu H, Xu Z, Xu P. The multifaceted roles of the transcription factor *SP1* in the pathogenesis of Alzheimer’s disease: From molecular regulation to therapeutic targets. Alzheimers Dement (N Y). 2026;12(2):e70211. Published 2026 Apr 17. doi:10.1002/trc2.70211

19. Li Y, Sun S. RNA dysregulation in neurodegenerative diseases. EMBO J. 2025;44(3):613–638. doi:10.1038/s44318-024-00352-6

20. Reiter F, Wienerroither S, Stark A. Combinatorial function of transcription factors and cofactors. Curr Opin Genet Dev. 2017;43:73–81. doi:10.1016/j.gde.2016.12.007

21. Nasser J, Bergman DT, Fulco CP, et al. Genome-wide enhancer maps link risk variants to disease genes. Nature. 2021;593(7858):238–243. doi:10.1038/s41586-021-03446-x

22. Ward LD, Kellis M. Interpreting noncoding genetic variation in complex traits and human disease. Nat Biotechnol. 2012;30(11):1095–1106. doi:10.1038/nbt.2422

23. Citron BA, Dennis JS, Zeitlin RS, Echeverria V. Transcription factor Sp1 dysregulation in Alzheimer’s disease. J Neurosci Res. 2008;86(11):2499–2504. doi:10.1002/jnr.21695

24. Yang H, Wang L, Zang C, et al. Src Inhibition Attenuates Neuroinflammation and Protects Dopaminergic Neurons in Parkinson’s Disease Models. Front Neurosci. 2020;14:45. Published 2020 Feb 18. doi:10.3389/fnins.2020.00045

25. Zhu F, Choi BY, Ma WY, et al. COOH-terminal Src kinase-mediated c-Jun phosphorylation promotes c-Jun degradation and inhibits cell transformation. Cancer Res. 2006;66(11):5729–5736. doi:10.1158/0008-5472.CAN-05-4466

26. Yamamoto H, Koga H, Katoh Y, Takahashi S, Nakayama K, Shin HW. Functional cross-talk between Rab14 and Rab4 through a dual effector, RUFY1/Rabip4. Mol Biol Cell. 2010;21(15):2746–2755. doi:10.1091/mbc.e10-01-0074

27. Scott HS, Anson DS, Orsborn AM, et al. Human alpha-L-iduronidase: cDNA isolation and expression. Proc Natl Acad Sci U S A. 1991;88(21):9695–9699. doi:10.1073/pnas.88.21.9695

