## Supplementary document for "Single-cell regulatory networks reveal convergent transcriptional mechanisms in Parkinson’s and Alzheimer’s disease"

### Supplementary Tables

**Supplementary Table 1: Gene regulatory networks constructed using NIH data (40–64-year age group). The table summarises the numbers of transcription factors (TFs), genes and cis-regulatory elements (CREs) identified across seven cell types.**

| Cell type | Cells | GRN connections | TFs | Genes | CREs | PD variants located in CREs | AD variants located in CREs |
| --- | --- | --- | --- | --- | --- | --- | --- |
| Excitatory Neurons | 141845 | 31300 | 50 | 7024 | 6737 | 51 | 14 |
| Inhibitory Neurons | 71504 | 1936 | 64 | 1621 | 1527 | 9 | 2 |
| Astrocytes | 50107 | 208 | 23 | 98 | 90 | 0 | 0 |
| Oligodendrocytes | 212416 | 41 | 29 | 22 | 25 | 0 | 0 |
| OPCs | 30702 | 86 | 33 | 53 | 55 | 0 | 3 |
| Microglia | 27328 | 34 | 17 | 29 | 27 | 0 | 0 |
| Vascular Cells | 6980 | 95 | 51 | 76 | 71 | 0 | 0 |

**Supplementary Table 2: GRN connections inferred from different age groups in Excitatory Neurons**

| S. No | Age groups | Number of GRN connections |
| --- | --- | --- |
| 1 | <20 | 31 |
| 2 | 20-39 | 15267 |
| 3 | 40-64 | 31300 |
| 4 | ≥65 | 5238 |

**Supplementary Table 3: Two of the nine PD-associated variants also predicted by AlphaGenome are located within a CRE containing TF-binding sites (TFBSs) that regulate the IDUA gene.**

| Gene | CREs | Variants | TFs | Position | TFBS sequence | Impact of variant on TF binding |
| --- | --- | --- | --- | --- | --- | --- |
| **IDUA** | chr4:986773-987273 (Also in EPD) | chr4:987108:C>A | KMT2A.H12INVIVO.0.P.B | chr4 :987106-987129 | C CGCGCTGCTGGCGCTCCTGGCC | A:-1.46765<br>C:0.696682 |
| | | chr4:987144:G>A | KMT2A.H12INVIVO.0.P.B | chr4 :987139-987162 | CCG CGCCCCCGGTGGCCCCGGCC | G: 1.201342<br>A: -1.975882 |
| | | | SP3.H12INVIVO.0.P.B | chr4: 987136-987155 | GCCACC GGGGGCGCGGCCA | G: 1.0205953<br>A: -0.942193 |
| | | | SP2.H12INVIVO.1.P.B | chr4: 987133-987154 | CCACCGGG GGCGCGGCCAGGA | G: 1.231236<br>A: -0.676336 |

**Supplementary Table 4: AD-associated five genes i.e., ZBTB16, DYNC1L1, PTK2B, SP1 and VEGFA along with the associated CREs and TFs that were supported by both EPD and RegNetwork**

| Gene | CRE | TF |
| --- | --- | --- |
| ZBTB16 | chr11:114059340-114059840 | SP1 |
| DYNC1L1 | chr7:95772313-95772813 | SP1 |
| PTK2B | chr8:27311174-27311674 | SP1 |
| SP1 | chr12:53379657-53380157 | SP3 |
| VEGFA | chr6:43769824-43770324 | SP3 |

#### Supplementary Figures

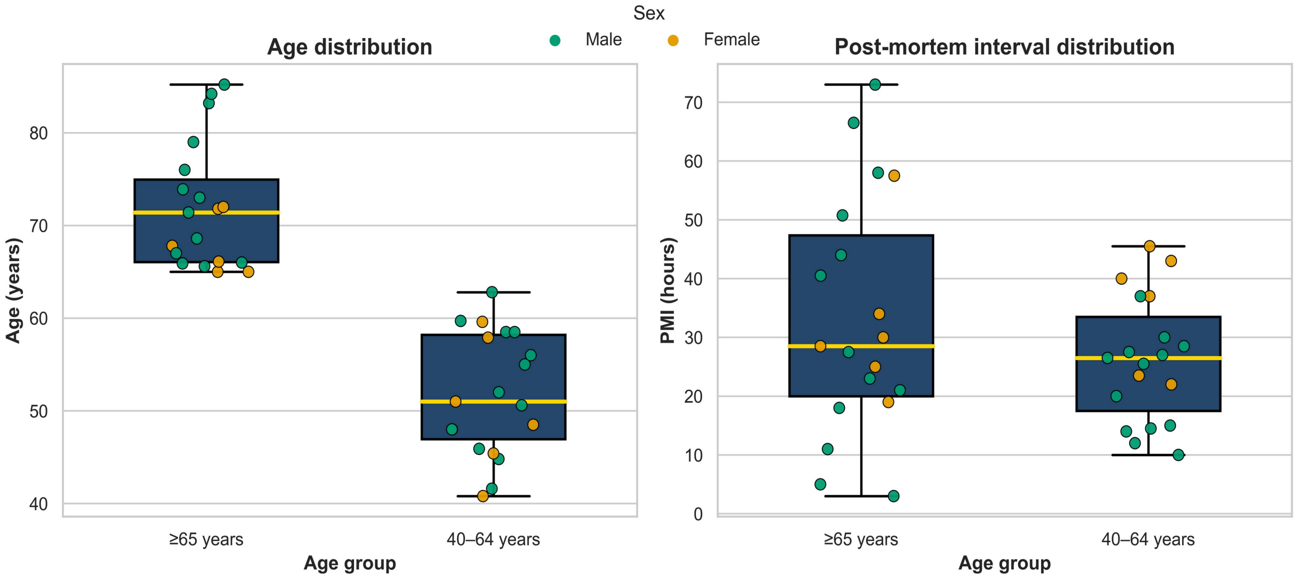



**Supplementary Figure 1: This figure shows the age distribution and PMI (Post-Mortem Interval) distribution for the age group >65 and 40-64 age group.**

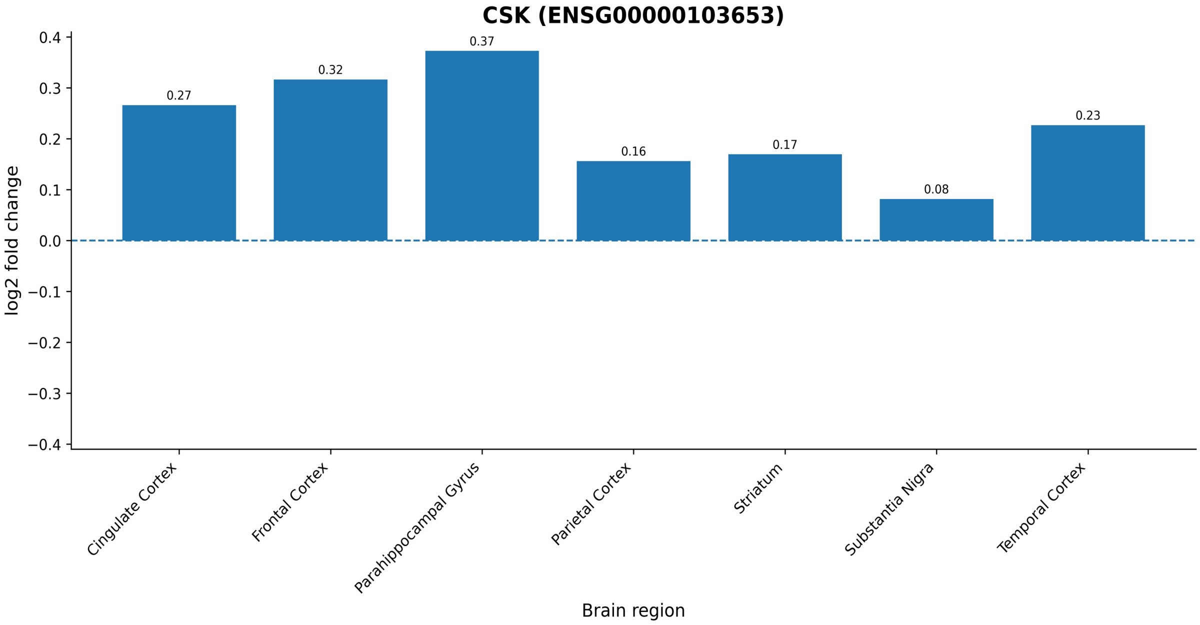


**Supplementary figure 2 (a): The log2 fold change of expression between PD and Control for CSK gene across different brain regions**

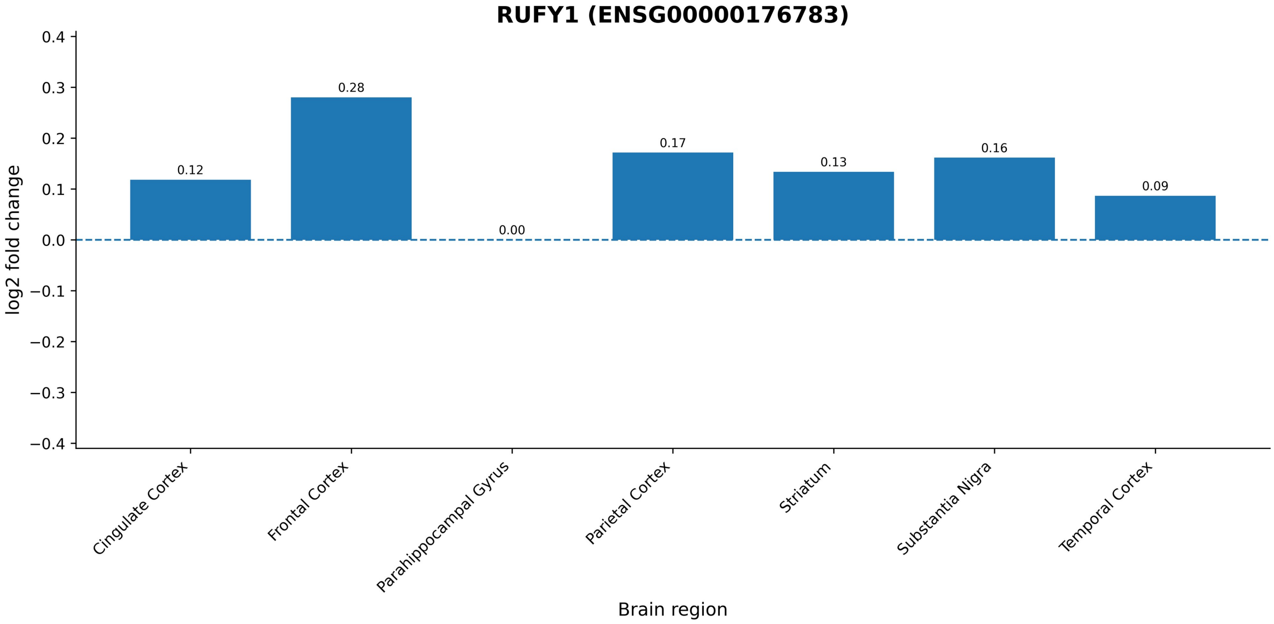


**Supplementary figure 2 (b): The log2 fold change of expression between PD and Control for RUFY1 gene across different brain regions**

### CSK gene (CRE: chr15:74781820-74782320)

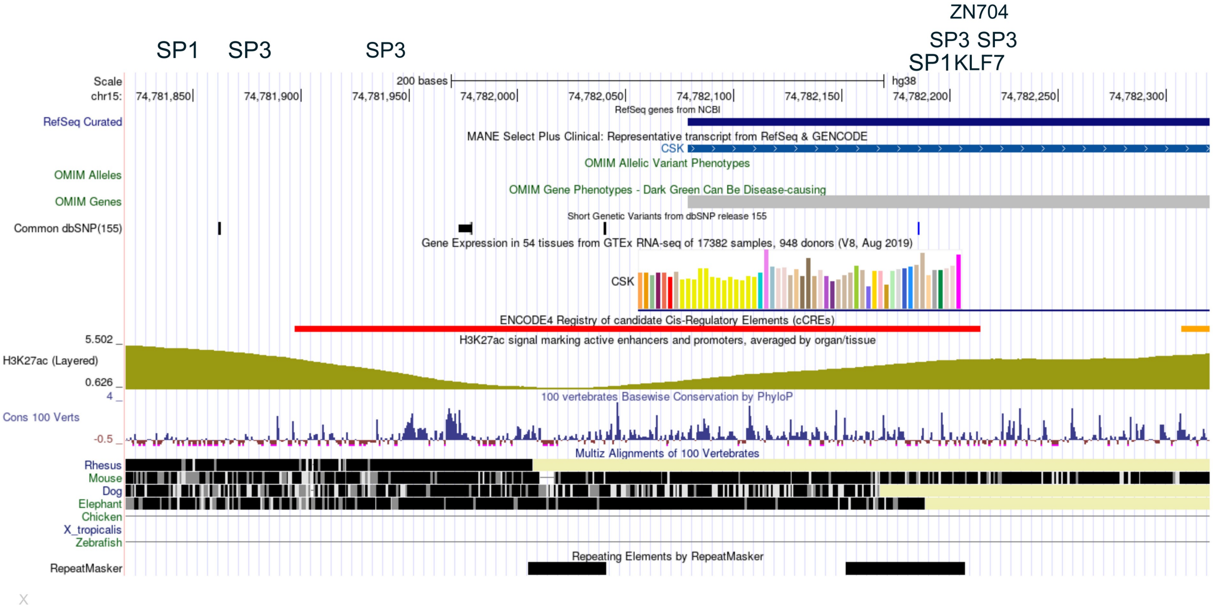


**Supplementary figure 3 (a): This figure shows the CRE/promoter of CSK gene, its conserved sites and mapped TFBS (Transcription Factor Binding Sites). This CRE-CSK association and CSK-SP1 interaction are supported by EPD and RegNetwork.**

#### RUFY1 (Promoter: chr5:179550544-179551044)

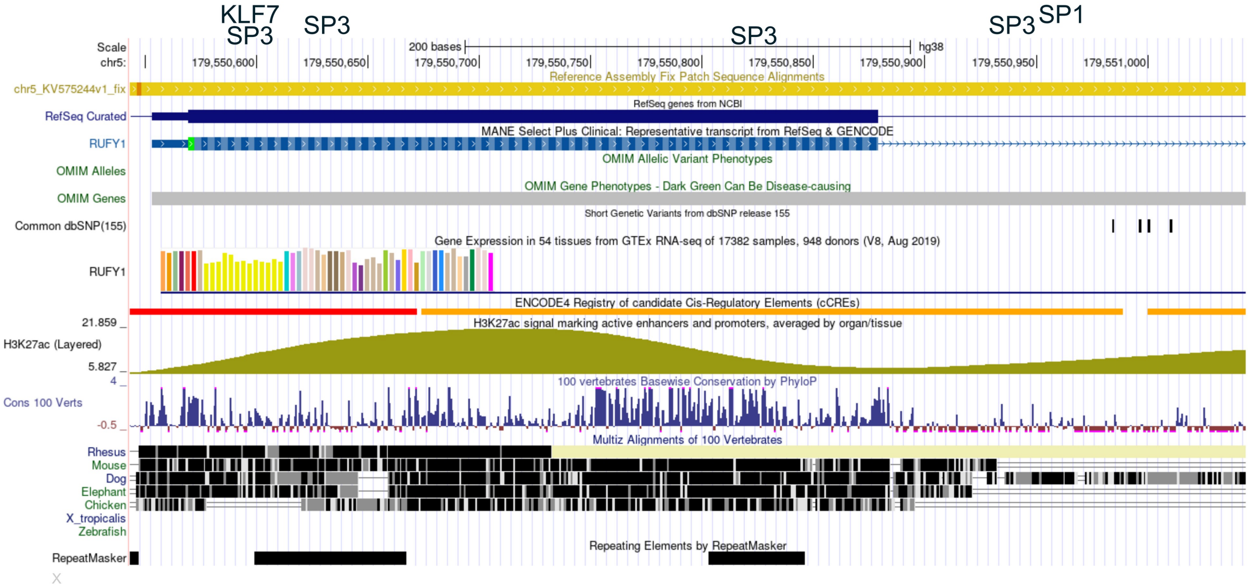


**Supplementary figure 3 (b): This figure shows Promoter of RUFY1 gene, its conserved sites and mapped TFBS.**

#### RUFY1 (Enhancer: chr5:179559364-179559864)

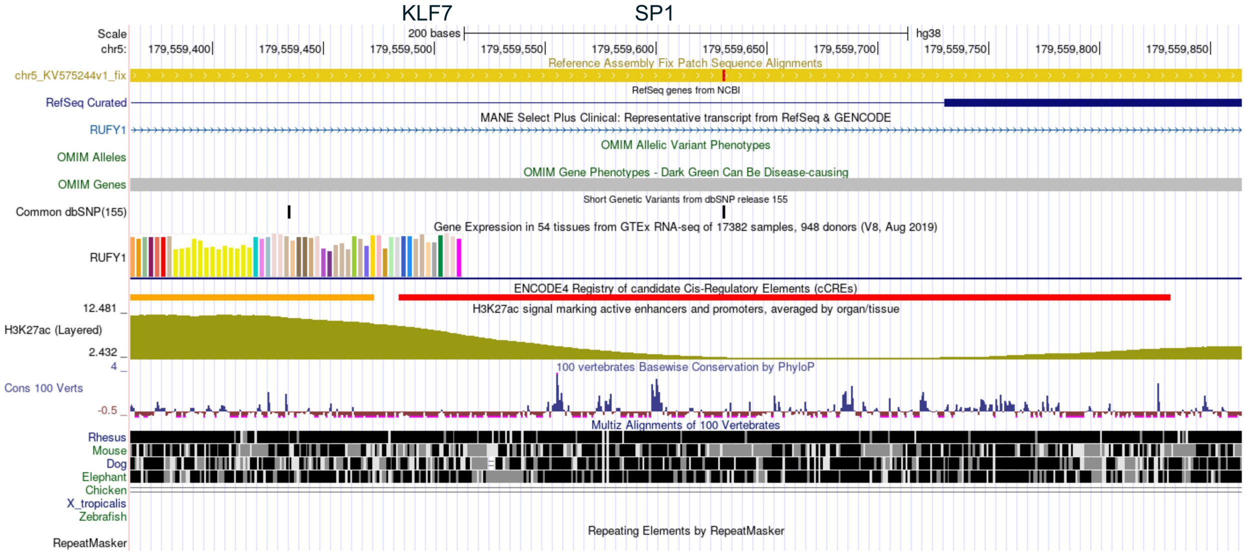


**Supplementary figure 3 (c): This figure shows Enhancer region of RUFY1 gene, its conserved sites and mapped TFBS. This CRE-RUFY1 association and RUFY1-SP1 interaction are supported by EPD and RegNetwork.**

### IDUA gene having PD variants mapped to TFBS

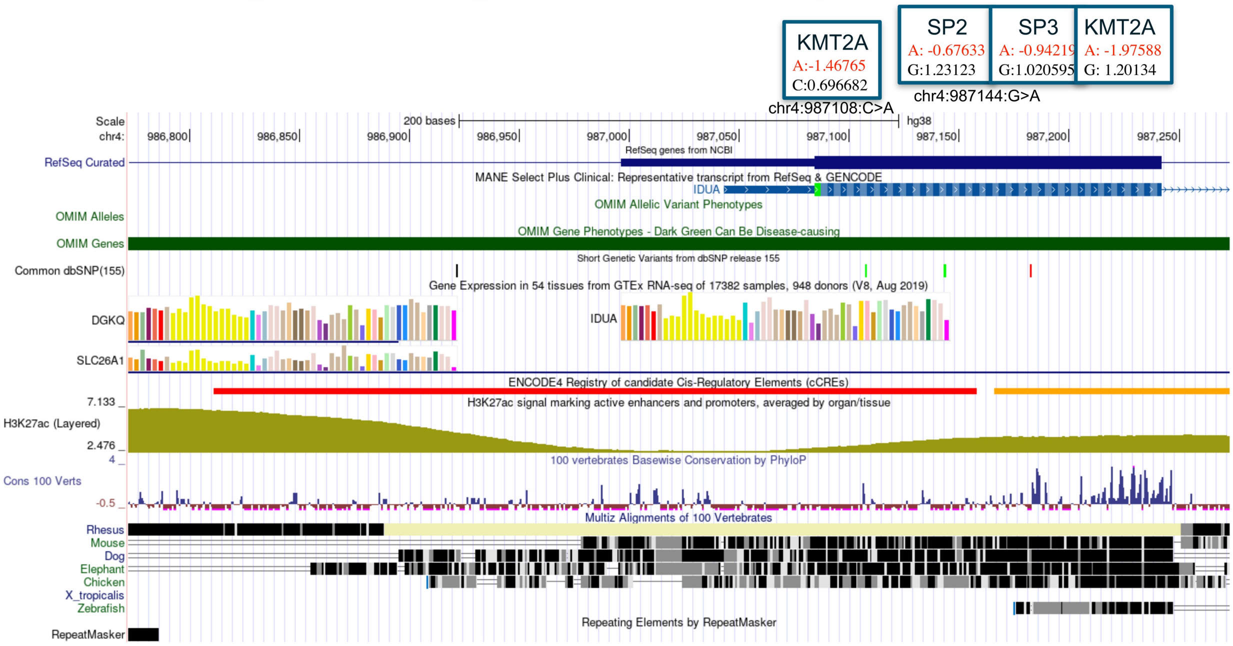


**Supplementary figure 3 (d): This figure shows Promoter region of IDUA gene, its conserved sites and mapped TFBS.**

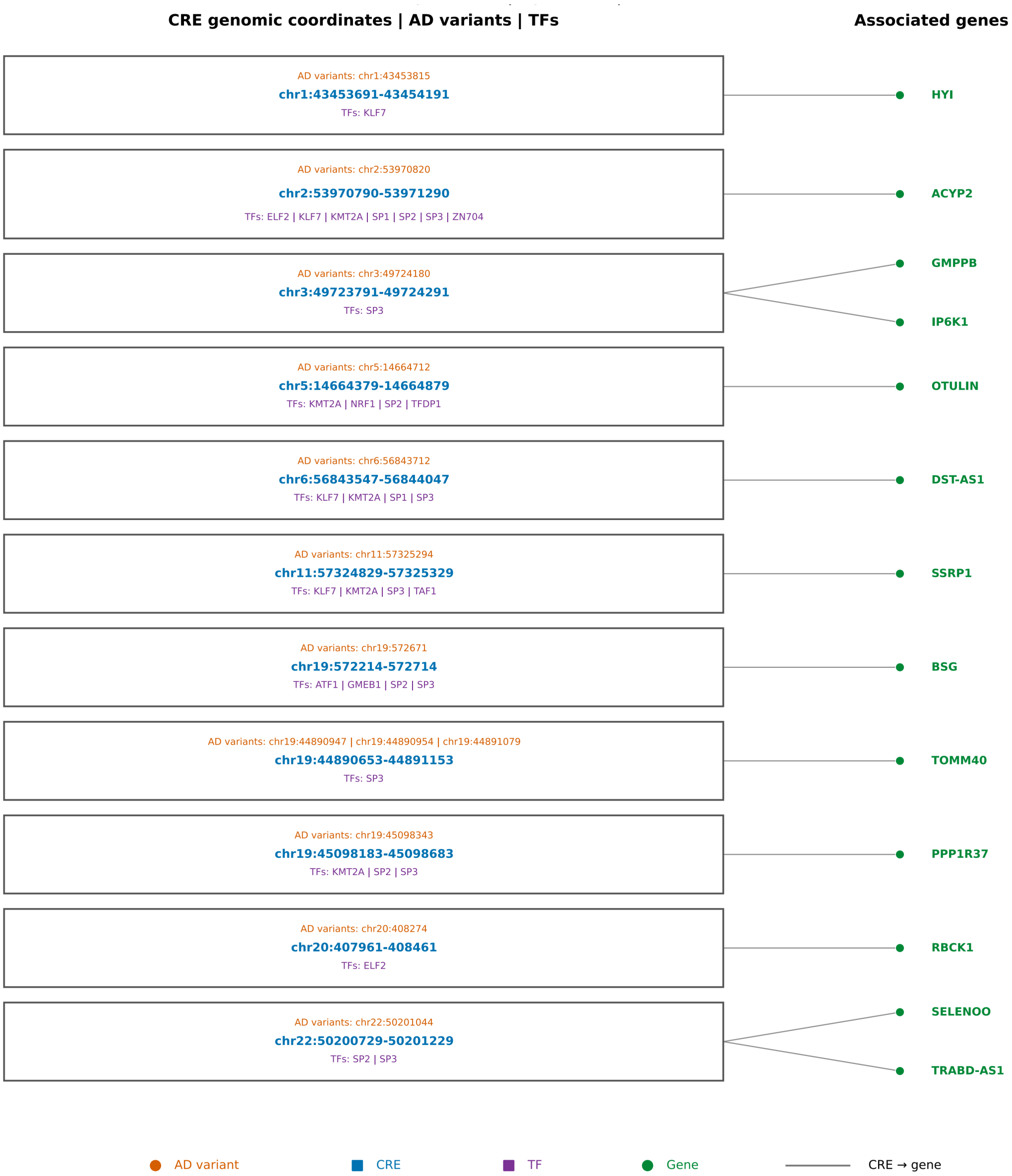


**Supplementary Figure 4: This figure shows the CREs mapped to the AD variants, bound by TFs regulating associated genes (shown on the right side)**

#### Biological Processes Associated with PD-Regulated Genes

Gene Ontology Biological Process (GO-BP) enrichment analysis was performed to investigate the functional pathways represented by genes within the GRN.

Genes associated with highly connected TFs, including SP2, SP3 and KLF7, were enriched for neuronal and cellular homeostasis pathways such as protein stabilisation, response to unfolded protein and SNARE complex assembly (supplementary Figure 5)-overall enrichment.

When PD DEGs were analysed separately according to direction of expression change, upregulated genes were enriched for immune and stress-related pathways, including defence response, innate immune signalling, response to stress, reactive oxygen species biosynthesis and protein ubiquitination.

In contrast, downregulated genes were enriched for mitochondrial organisation, oxidative phosphorylation, mitophagy, autophagy, vesicle trafficking and lipid metabolism pathways.

These findings are consistent with biological processes previously implicated in PD pathogenesis and demonstrate that the inferred network captures genes involved in established disease-relevant pathways.[1,2]

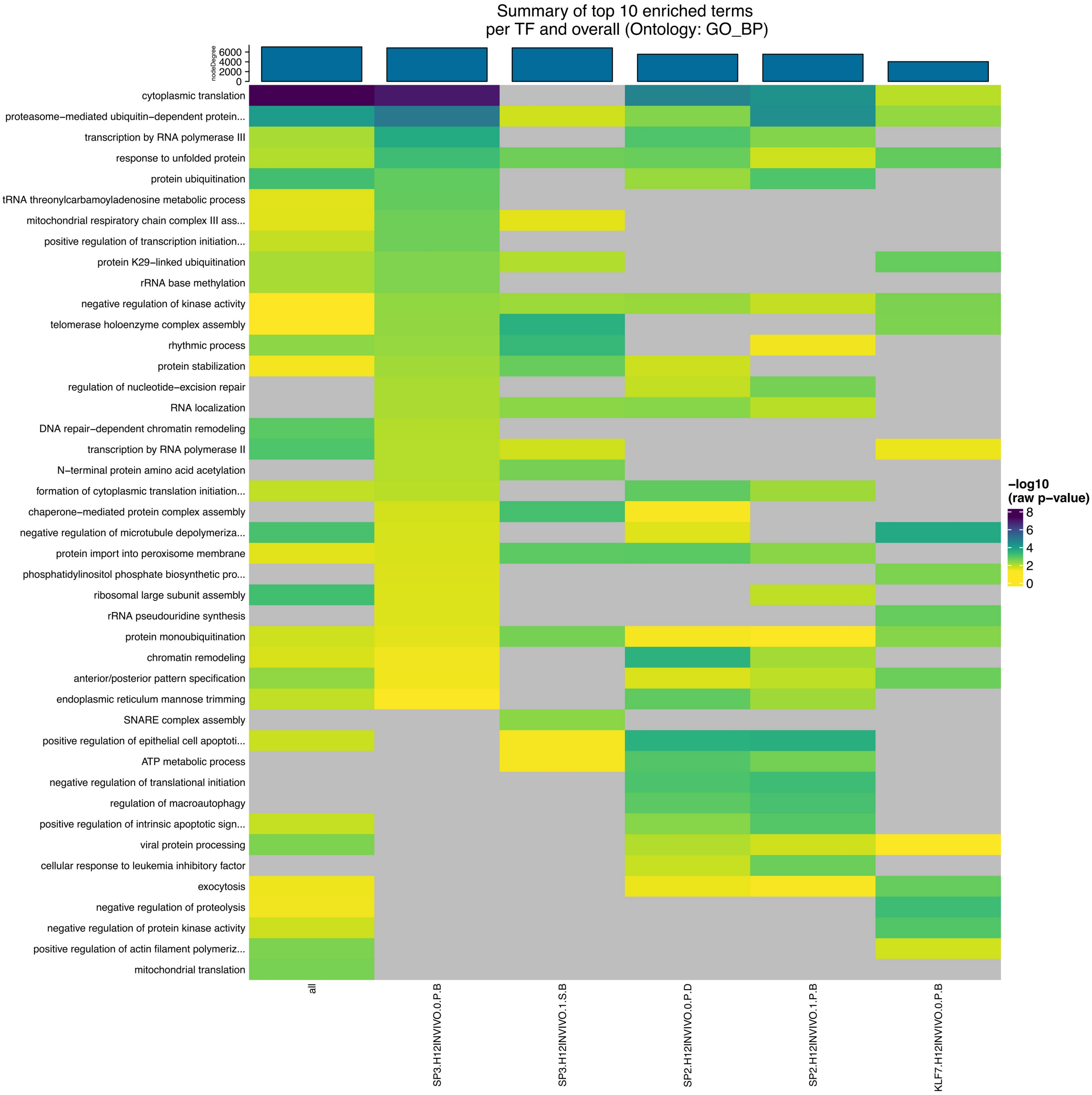


**Figure 5: This figure shows the TFs regulating genes contribute to the biological process mentioned in y-axis. This list shows the diverse biological process (mostly relevant to excitatory neurons) indicating diverse genes involved in many important processes such as response to unfolded protein and protein stabilization. We have predicted regulatory mechanisms of all genes involved in these GO_BP terms showing the significance of our work.**

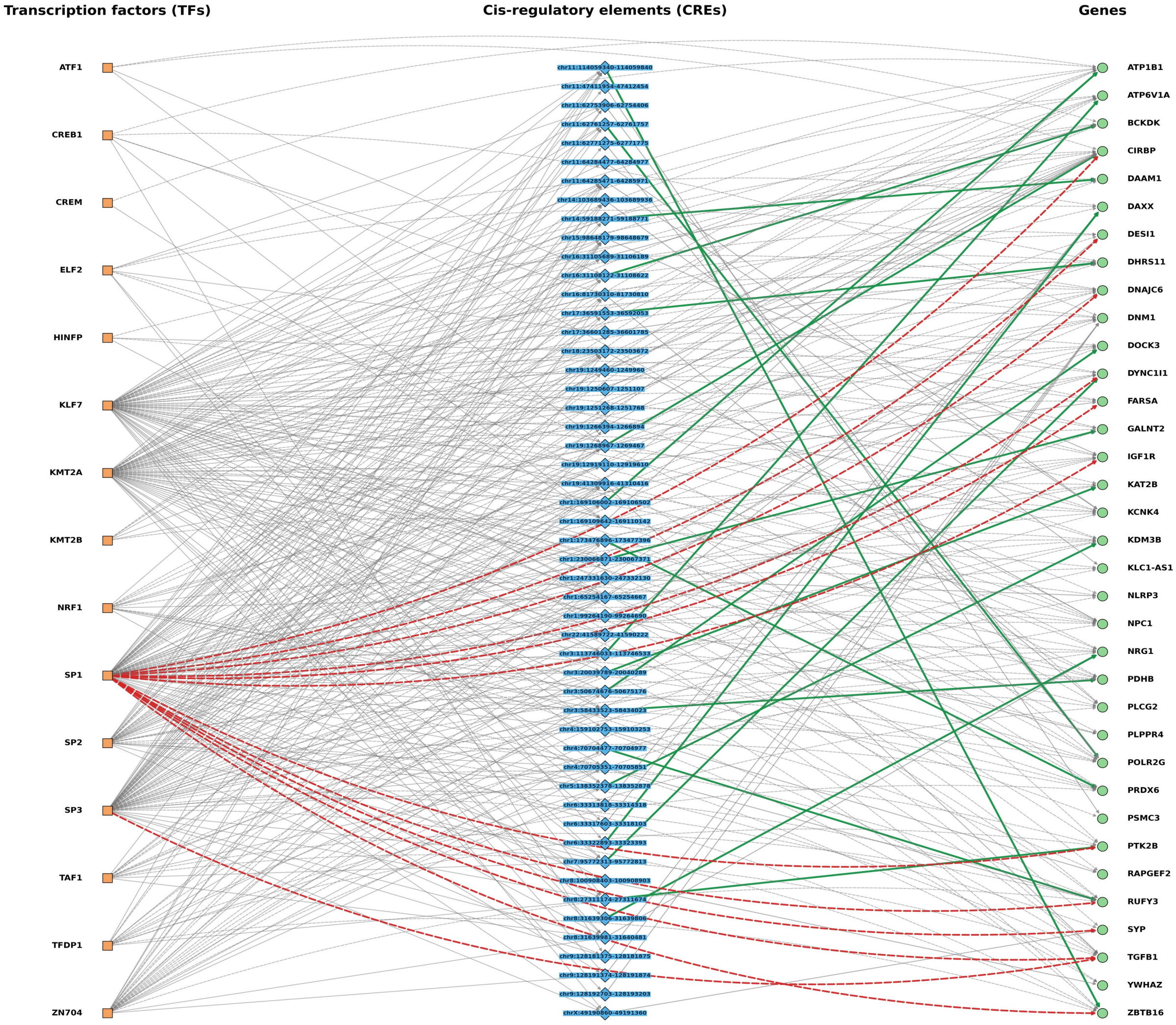


**Supplementary Figure 6: This figure shows the 35 AD target genes predicted to be regulated by SP1 and other TFs that co-bind with SP1 transcription factor. The red edges show TF-gene associations supported by RegNetwork and green edges show CRE-gene associations supported by EPD.**

#### References


1. Li W, Shen J, Wu H, et al. Transcriptome Analysis Reveals a Two-Gene Signature Links to Motor Progression and Alterations of Immune Cells in Parkinson's Disease. *J Parkinsons Dis*. 2023;13(1):25-38. doi:10.3233/JPD-223454
2. Quan Z, Ku CY, Xie T, Fok HT, Schweitzer D, Akefe IO. Mitochondrial dysfunction and disrupted neuronal lipid homeostasis in Parkinson's disease: Potential mechanisms and therapeutic implications. *Exp Neurol*. 2026;400:115703. doi:10.1016/j.expneurol.2026.115703
